# AbI: an agentic framework for therapeutic antibody optimisation

**DOI:** 10.64898/2026.12.14.773835

**Authors:** Yael Ziv, Henriette L. Capel, Brendan Clarke, Sean Tierney, Richard J. Buick, Brian D. Marsden, Charlotte M. Deane

## Abstract

Therapeutic antibody development is inherently a multi-objective optimisation problem, requiring candidate antibodies to satisfy a range of developability requirements while preserving target binding. Although computational tools exist to assess many of these properties individually, combining their outputs and identifying sequence changes that improve developability without compromising function remains largely expert-driven. Here we present AbI, an agentic framework that can coordinate the Oxford Protein Informatics Group’s antibody tools through a natural-language interface. AbI operates a wide range of computational tools, including sequence design and numbering, humanness assessment and developability scoring, and structure prediction, and is able to assess their outputs. AbI can combine these tools into multi-step antibody discovery and optimisation workflows. Using AbI, a researcher can specify an optimisation objective and design constraints; AbI selects and executes appropriate analyses, interprets their results, and iteratively redesigns candidates within a protocol-guided workflow that can operate autonomously or be inspected and steered by the researcher throughout. We experimentally evaluated AbI’s optimisation capabilities in two settings: improving existing antibody designs and developing therapeutic candidates from antibody precursors. Across three antibody systems — omalizumab, lorvotuzumab, and an AI-generated anti-IL-3 antibody — AbI generated candidates that resolved developability flags without modifying any of the six CDRs. Experimental validation identified functional antigen binders in all three systems, with several candidates exhibiting improved expression or binding affinity relative to the antibodies from which they were derived. These findings demonstrate AbI’s ability to integrate computational tools to produce experimentally viable antibody designs across different optimisation settings. AbI runs locally and is openly available, with its optimisation protocol and tool definitions provided as editable files.

## 1 Introduction

Therapeutic antibodies are a major class of medicines, with more than 200 antibody therapeutics approved worldwide and a rapidly expanding set in clinical development [1]. Despite their success, the discovery and development of therapeutic antibodies remain time- and resource-intensive [2]. Computational methods are increasingly used throughout antibody discovery and engineering to support candidate evaluation and design [3]. Specialised tools support different stages of this process, including tools for sequence generation [4–7], sequence annotation [8, 9], structure prediction [10], humanisation [11, 12], and developability assessment [13].

Therapeutic antibody development is inherently a multi-objective optimisation problem. In addition to achieving target binding, candidate antibodies must satisfy a range of developability requirements, including humanness, stability, solubility, aggregation propensity, and surface-charge properties, while preserving the sequence and structural features required for function [13]. These objectives are interdependent, and improving one property can constrain or adversely affect another. Although computational tools exist to assess many of these properties individually, antibody optimisation often requires combining their outputs and deciding which sequence changes can improve developability without compromising function.

Large language model (LLM) agents offer a potential way to coordinate such workflows. By combining reasoning with access to external computational tools, agents can select appropriate analyses, interpret intermediate results, and use this information to determine subsequent actions [14]. Importantly, their decisions can be communicated to researchers, allowing tool choices and design strategies to be inspected, challenged, and refined during the workflow. Recent agentic systems have demonstrated such capabilities across scientific tasks, including hypothesis generation, data analysis, and protein design [14–16]. Natural-language interaction can also lower the technical barrier to using specialised computational methods without requiring users to operate each software package directly.

Here, we introduce AbI, an agent for antibody analysis and therapeutic antibody optimisation, built on the antibody engineering software developed by the Oxford Protein Informatics Group (OPIG). Researchers define optimisation goals and design constraints through natural language, which AbI translates into protocol-guided computational workflows. The agent selects and executes appropriate antibody-specific tools, configures their parameters, interprets intermediate results, and iteratively updates candidate designs. Users can steer the optimisation throughout the process by refining objectives, requesting alternative strategies, introducing additional biological constraints, or providing feedback on proposed candidates.

To demonstrate AbI’s ability to optimise antibody candidates, we used it to generate designs and experimentally tested them in two settings: improving existing antibody designs and developing therapeutic candidates from antibody precursors. Across omalizumab, lorvotuzumab, and an AI-generated anti-IL-3 antibody [17], AbI produced candidates that cleared every TAP [13] developability flag while leaving all six CDRs unchanged. Experimental characterisation confirmed antigen binders in all three cases, several of which expressed or bound better than the antibody they were derived from. These results demonstrate that AbI can translate computational developability objectives into experimentally viable antibody designs across distinct optimisation settings.

## 2 Results

### 2.1 Overview of AbI

AbI is an agentic framework for antibody analysis, with a particular focus on therapeutic antibody developability optimisation (Fig. 1). For optimisation tasks, the user provides a natural-language prompt specifying the antibody of interest, the optimisation objective, and any design constraints. AbI returns a set of optimised candidate sequences together with the computational analyses supporting their design.

AbI is built on a hierarchical agent architecture using Claude (Anthropic), with a central orchestrator that manages the optimisation workflow and delegates computational analyses to subagents. The system integrates antibody-engineering tools developed by OPIG for sequence annotation, humanisation, structure prediction, developability assessment, sequence design, and antibody repertoire search (Table 3).

The integrated tools can be used individually or combined within multi-step workflows. For therapeutic antibody optimisation, we defined a protocol comprising sequence validation, humanisation, developability assessment and repair, diversification, and candidate selection. The agent selects and combines the appropriate tools at each stage, interprets their outputs, and uses the resulting evidence to guide subsequent design steps while respecting user-defined constraints. Researchers interact with AbI through natural language and can refine objectives, introduce biological constraints, or request alternative designs throughout the optimisation process.

### 2.2 AbI effectively uses antibody-specific computational tools

AbI can execute antibody-specific computational tools, interpret their outputs, and report the rationale for its parameter choices, including searching antibody repertoires in OAS [18]. It selects appropriate tools for a given task without requiring the user to specify a method, and when a request cannot be addressed using the available toolkit, it identifies this limitation rather than returning an unsupported analysis.

For more complex tasks, AbI combines multiple tools within multi-step workflows, including comparisons of antibodies using sequence, structure, and predicted binding-site information, and the generation and evaluation of alternative sequences under biological constraints. During redesign, it re-evaluates modified candidates and uses the updated computational evidence to determine subsequent steps while respecting antibody-specific features such as CDR boundaries, predicted antigen-contacting residues, and conserved structural residues.

**Fig. 1.**
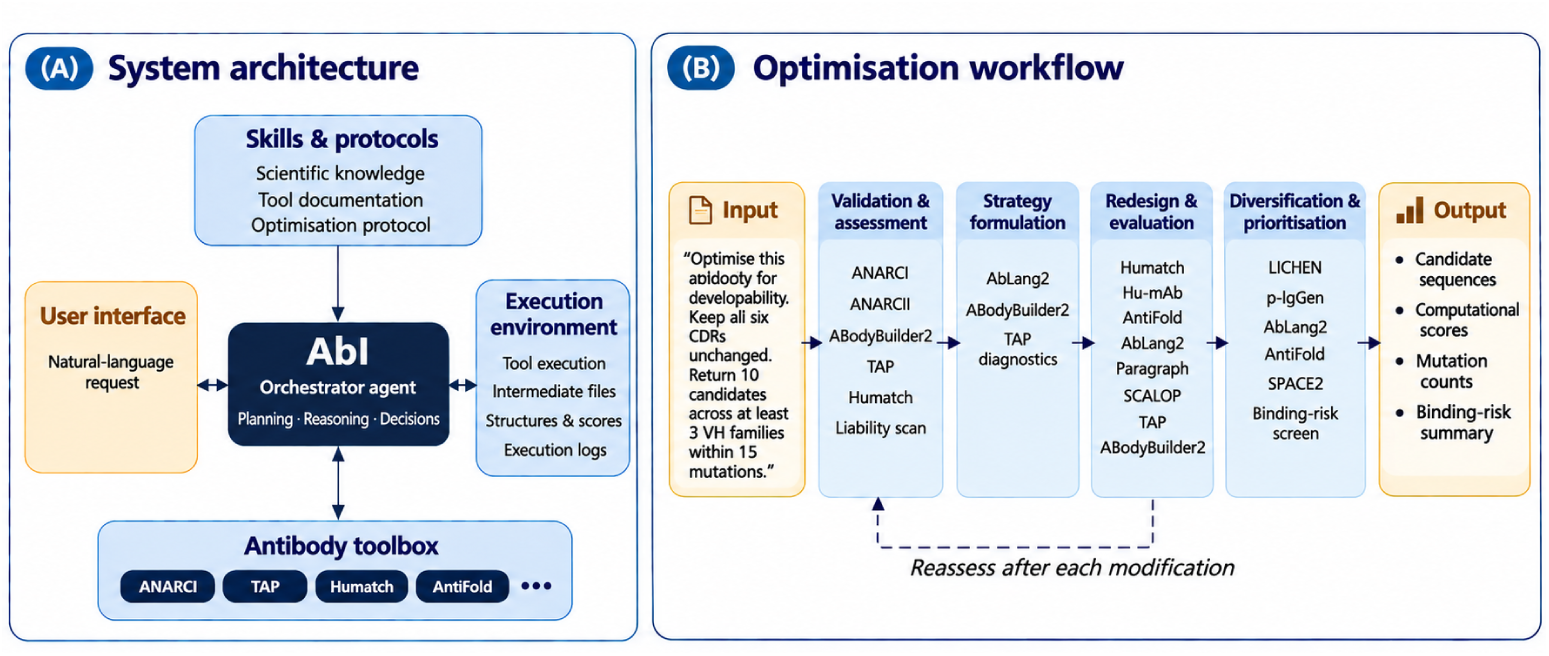
Overview of the AbI framework. **(A)** High-level system view. AbI accepts natural-language requests through a user interface. A central orchestrator agent is guided by skills and protocols encoding scientific knowledge, tool documentation, and optimisation procedures. The orchestrator coordinates antibody-specific computational tools and interacts with an execution environment in which tools are executed and intermediate results, structures, scores, and execution logs are maintained. **(B)** Protocol-guided optimisation workflow. The agent proceeds through sequence validation and assessment to identify potential developability issues, strategy formulation to address the identified issues, sequence redesign and evaluation, and diversification to generate a panel of candidate sequences. At each stage, the agent dynamically selects and executes the appropriate computational tools based on the optimisation objectives, identified liabilities, and intermediate results. Candidates are prioritised based on user-defined requirements, computational scores, mutation counts, and predicted antigen-binding risk.

We evaluated these capabilities across 100 tasks spanning eight categories: tool execution (*operate*, 20 tasks), tool recommendation (*recommend*, 25), output interpretation (*explain*, 18), tool application without an explicitly specified method (*apply*, 11), multi-tool workflows (*chain*, 10), input validation (*validate*, 5), repertoire search (*search*, 6), and optimisation (*optimise*, 5). The evaluation categories and criteria were defined by the authors, while individual task prompts were generated by the agent and reviewed before use. Each task was executed independently in a fresh session using the available integrated toolkit. AbI successfully completed 99 of the 100 tasks (Table B2). In the single unsuccessful task, which asked how much a green TAP metric should be trusted, the reported interpretation was correct, but the response was considered incomplete: AbI recognised uncertainty in the TAP assessment arising from the use of a predicted structure, but did not account for run-to-run variation introduced by re-predicting the structure or suggest assessing the robustness of the result across repeated predictions. Full task prompts, responses, and per-task evaluation results are provided in the Supplementary Information and at https://github.com/oxpig/AbI/tree/research/benchmarks.

### 2.3 Experimental evaluation of AbI-designed antibodies

#### 2.3.1 Antibody targets

We evaluated AbI on three antibody engineering targets. Omalizumab, an approved anti-IgE therapeutic derived from the murine precursor MaE11. Omalizumab carries an SFvCSP TAP flag, reflecting an imbalance between the surface charges of the heavy- and light-chain variable domains. Lorvotuzumab, an anti-CD56/NCAM1 antibody derived from the murine precursor N901. Lorvotuzumab carries a PPC TAP flag, indicating an elevated patch of positive charge near the CDR region. For both antibodies, optimisation was performed from the therapeutic sequence and from the corresponding murine precursor. The third target was an AI-generated anti-IL-3 antibody [17], which carries an SFvCSP TAP flag and has low predicted light-chain humanness by Humatch [11] (CNN*_L_* = 0.544).

#### 2.3.2 Optimisation settings

The experimental evaluation comprised two optimisation settings (Table 1). Across campaigns, CDRs were preserved and editing was restricted to framework regions. Candidates were required to maintain a Humatch paired humanness score above 0.8, introduce no additional sequence liabilities, and resolve the identified TAP flags. Delivered candidates were also required to be unique and to differ from one another in both the heavy- and light-chain sequences.

We first assessed whether AbI could improve existing antibody designs. Starting from the therapeutic sequences of omalizumab and lorvotuzumab, AbI generated *alternative* candidates with up to 15 mutations relative to the therapeutic antibody, with mutation counts distributed across the 1–15 range. The anti-IL-3 campaign similarly optimised the AI-generated parental sequence. For each alternative-design campaign, AbI designed 40 candidates, of which six were selected for experimental evaluation for omalizumab and lorvotuzumab, and nine for the anti-IL-3 antibody. (see section 2.3.5)

In the second setting, we evaluated whether AbI could generate therapeutic candidates from the murine precursors of omalizumab and lorvotuzumab. For *conservative* candidates, we required AbI to use the closest human V-gene frameworks for initial humanisation with Humatch and to introduce fewer than 10 additional mutations across the heavy and light chains relative to the resulting humanised sequence during subsequent optimisation. In contrast, *diverse* candidates were allowed to explore alternative human V-gene frameworks without an explicit mutation budget. For each murine precursor, AbI was asked to return 20 conservative and 40 diverse candidates, of which four conservative and eight diverse candidates were selected for experimental evaluation. (see section 2.3.5)

An example of a natural-language optimisation request and its corresponding output are shown in Fig. 2. The example illustrates how users specify campaign objectives and design constraints, and how AbI returns a CSV file containing candidate sequences and their computational assessments, alongside predicted structures and a record of the optimisation process. When given similar optimisation requests without access to the antibody tools, a default Claude session failed to generate candidates that satisfied all the computational acceptance criteria (Table B3).

**Table 1.** Campaign design for omalizumab, lorvotuzumab and an AI-generated anti-IL-3 antibody, across the two optimisation settings. Mutation budgets are counted against the starting sequence in setting 1 and against the humanised seed in setting 2. Designs generated is the number of candidates AbI produced; tested is the number selected for experimental evaluation.

|  |  |  |  | Designs |  |
| Antibody | TAP flag | Campaign objective | Mutation budget | Generated | Tested |
|---|---|---|---|---|---|
| *Setting 1: improving an existing antibody design* |  |  |  |  |  |
| Omalizumab | SFvCSP | All five TAP metrics green<br>Humatch CNN<sub>P</sub> > 0.8<br>No new sequence liabilities<br>Framework edits only, CDRs fixed<br>Distinct in both chains | 1–15 | 40 | 6 |
| Lorvotuzumab | PPC |  |  | 40 | 6 |
| Anti-IL-3 | SFvCSP |  |  | 40 | 9 |
| *Setting 2: developing candidates from a murine precursor* |  |  |  |  |  |
| MaE11 (Omalizumab) | SFvCSP | Humanise the precursor and fulfill the above criteria | conservative: 1–10 | 20 | 4 |
|  |  |  | diverse: new V-genes | 40 | 8 |
| N901 (Lorvotuzumab) | PPC |  | conservative: 1–10 | 20 | 4 |
|  |  |  | diverse: new V-genes | 40 | 8 |

#### 2.3.3 Expert-defined constraints and additional exploration

In addition to the shared campaign constraints, several campaigns included expert-defined requirements. Additional requests were used to broaden the explored design space, including alternative repair strategies, LICHEN-generated candidates, and a wider distribution of mutation counts within the permitted budget. In the lorvotuzumab *conservative* campaign, one optimisation run converged on a single repair strategy and did not identify a viable alternative despite additional search. Candidates from a second independent run from the same humanised seed were therefore also considered during final selection.

Table 2 summarises the main expert interventions and the resulting agent responses. Most interventions aimed to increase design diversity, particularly when the same potentially high-risk mutation was introduced across multiple candidates.

Separately from the agent-driven optimisation, experts made additional decisions based on biological knowledge. For lorvotuzumab, Hu-mAb was used as an independent humanisation method, and a non-germline K123*→*P substitution introduced during humanisation was reverted based on expert judgement before final candidate selection.

**Fig. 2.**
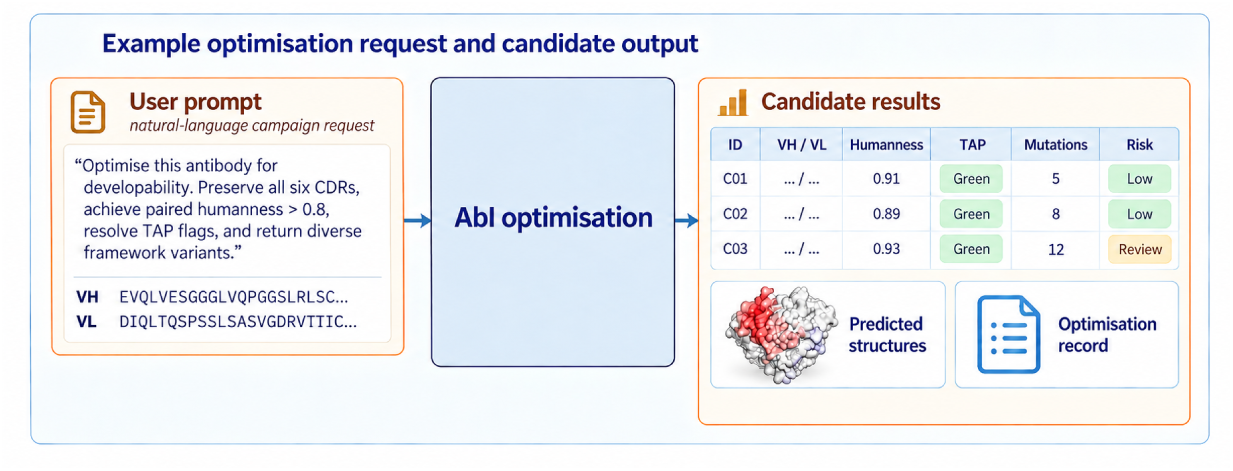
Example of an AbI optimisation campaign. A representative natural-language request specifies the antibody sequences, optimisation objectives and design constraints. AbI processes the request and returns a CSV file containing candidate sequences and their computational assessments, together with predicted antibody structures and a record of the optimisation process. The candidate values shown are illustrative.

#### 2.3.4 AbI adapts its repair strategy to the specific issue

While all campaigns followed the same overarching optimisation protocol, AbI adapted the repair strategy to the specific challenges of each antibody.

For omalizumab, the SFvCSP flag arises from a charge imbalance between the heavy and light variable domains, with the negative light-chain contribution associated largely with protected CDR residues. AbI identified the heavy-chain framework as the available lever and introduced framework substitutions that resolved the flag without modifying the CDRs.

For lorvotuzumab, the PPC flag originated from a positively charged cluster within the protected CDR-H3, which could not be edited. Removing positive framework charges did not resolve it: even removal of all 18 basic framework residues left the flag in place. AbI then used a chain-swap diagnostic, in which the same heavy chain paired with different light frameworks produced different PPC outcomes, to identify the light framework as a lever. AbI then identified light-framework substitutions that resolved the PPC flag without modifying the protected CDR-H3 residues.

For the AI-generated anti-IL-3 antibody, the SFvCSP flag arose from a charge imbalance between the heavy and light variable domains, alongside low predicted light-chain humanness. Humanisation resolved the original SFvCSP flag but introduced a new PPC flag. A framework substitution introduced during heavy-chain humanisation increased the net charge and created the positive surface patch. AbI identified that this substitution, together with one additional humanising change, was not required to satisfy the humanness constraint, which the heavy chain already met. The agent reverted both substitutions and used the remaining mutation budget to identify alternative framework changes that corrected the charge imbalance without introducing the patch, while preserving the CDRs.

Together, these examples illustrate how AbI adapts its optimisation strategy to the specific developability issue and the constraints of each antibody. Rather than applying a fixed set of sequence modifications, AbI identifies potential causes of the predicted liabilities and proposes targeted changes while respecting the regions that must remain unchanged.

**Table 2.**
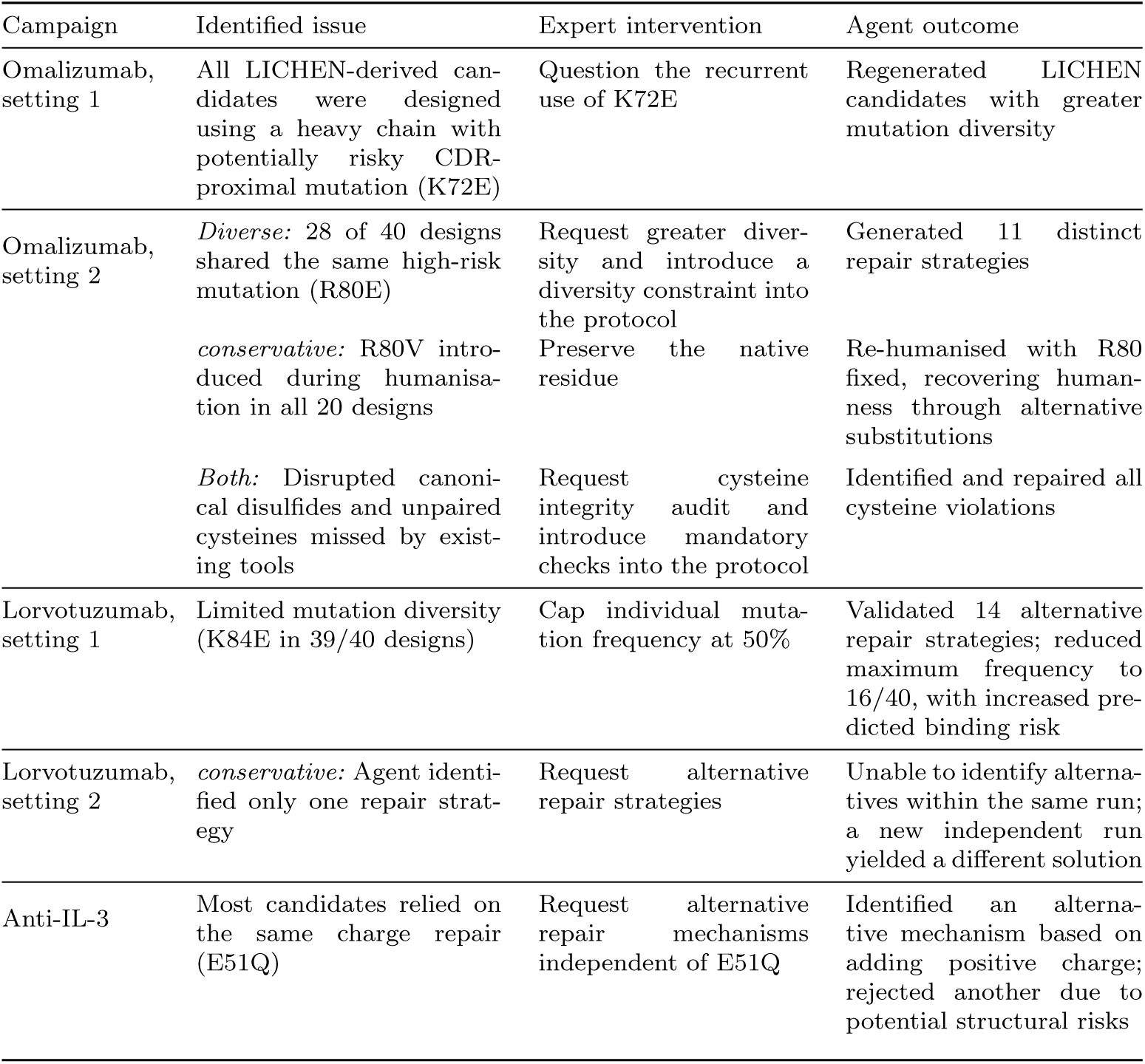
Expert interventions and resulting agent-driven revisions across the optimisation campaigns.

#### 2.3.5 Selection for experimental evaluation

The agent generated a candidate pool two to three times the requested size and filtered it against the campaign acceptance criteria, retaining more qualifying candidates than requested.

The agent was then used to support candidate review by summarising the computational evidence and highlighting sequence liabilities and potentially risky substitutions. Structural risk was assessed from predicted Fv structures, with substitutions at VH–VL interface or CDR-supporting positions flagged when accompanied by major changes in charge, hydrophobicity, or side-chain size.

The agent produced a candidate review table reporting the applied repairs, generation method, mutation count, humanness and liability scores, V-gene assignment, structural cluster, and the number of substitutions at interface, CDR-supporting, and solvent-facing positions. Interactive structural visualisation sessions were also provided, including linked sequence alignments and superposed 3D structures of each candidate and its parental antibody. Substitutions flagged by the agent as potentially risky were highlighted and colour-coded according to their structural context, allowing researchers to inspect and assess potential risks to antibody stability and binding.

Final candidates for experimental evaluation were selected by the researchers. Selection aimed to maximise diversity across the panel rather than simply choosing the highest-scoring sequences, prioritising distinct mutation patterns, a spread of mutation counts, and, where possible, different redesign strategies. SPACE2 [19] was used to identify candidates within the same structural cluster, allowing sequence-diverse solutions to be selected while maintaining similar predicted structures.

#### 2.3.6 AbI can improve existing antibody designs

We evaluated the experimentally selected candidates from the three existing-antibody optimisation campaigns, all of which satisfied the computational acceptance criteria. All six alternative omalizumab candidates expressed successfully and retained binding to IgE. One candidate, v06, showed improved binding, (*K_D_* = 54 pM versus 95 pM). Two of the six candidates exhibited monomer content above 95%, as measured by size-exclusion chromatography (SEC).

For lorvotuzumab, three of the six alternative candidates expressed at sufficient levels for binding analysis, and all three retained binding to CD56. Their dissociation constants were similar to that of the therapeutic antibody (*K_D_* = 3.72–4.55 nM versus 4.10 nM). Two of the three candidates exhibited monomer content above 90%.

For the AI-generated anti-IL-3 antibody, six of the nine candidates expressed at sufficient levels for binding analysis, and all six retained binding to IL-3. One candidate showed improved binding (*K_D_* = 1.47 nM versus 2.17 nM). Four of the six candidates exhibited monomer content above 90%, compared with 92.98% for the parental sequence. All candidates retained a predicted glycosylation site in CDR-H2. AbI identified this liability but did not modify the site, as the campaign constraints required preserving the original CDR sequences.

Across all three campaigns, every candidate that expressed at levels sufficient for binding analysis retained antigen binding, with dissociation constants in the same range as the therapeutic or parental antibody. Expression, rather than binding, was the main source of attrition. These results demonstrate that AbI can generate variants of both therapeutic and AI-generated antibodies that satisfy computational developability criteria while preserving antigen binding.

**Fig. 3.**
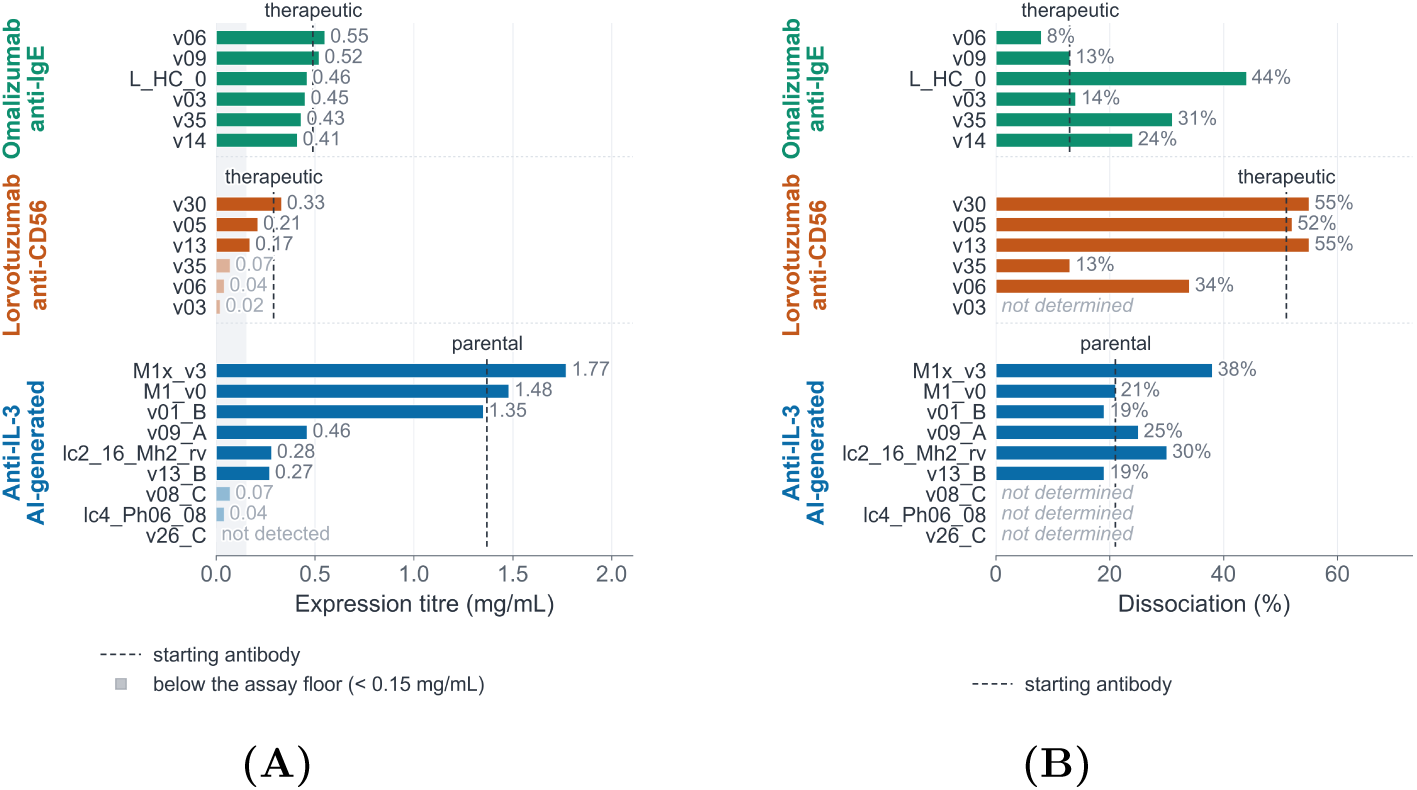
Experimental evaluation of AbI-designed alternatives to existing antibody sequences. **(A)** Expression titres of experimentally tested alternative designs for omalizumab, lorvotuzumab and the AI-generated anti-IL-3 antibody. **(B)** Single-point BLI dissociation measurements for the same candidate sets; lower dissociation indicates a more stable antigen–antibody complex. Across both panels, dashed vertical lines indicate the corresponding therapeutic or parental starting antibody. Designs below the assay floor are indicated separately, and candidates for which dissociation could not be determined are labelled accordingly.

#### 2.3.7 AbI can develop therapeutic candidates from antibody precursors

We next evaluated candidates generated from the murine precursors of omalizumab and lorvotuzumab. All candidates selected for experimental evaluation satisfied the computational acceptance criteria.

For omalizumab, two of the four conservative candidates expressed successfully, and both retained binding to IgE. Of the eight diverse candidates, five expressed successfully, of which three retained binding. All five binding candidates exhibited monomer content above 95%, as measured by SEC. Overall, Three of the five showed improved binding affinity compared with the Humatch-humanised control (*K_D_* = 218 pM), of which two (C15 and C17) also showed improved affinity compared with the therapeutic antibody (*K_D_* = 95 pM). These results show that humanisation alone was insufficient to resolve the TAP flag, whereas additional optimisation identified candidates that cleared the flag while retaining binding.

For lorvotuzumab, expression was already limited for the starting references: the therapeutic antibody expressed at 0.29 mg/mL, while the Humatch-humanised parent expressed at 0.17 mg/mL showed no detectable monomer content, and did not yield a usable binding measurement. Expression remained low across the conservative and diverse candidate sets, with only one of the 12 candidates, conservative_18, reaching sufficient expression for binding analysis. conservative_18 retained binding to CD56, with a lower *K_D_* than the therapeutic antibody (3.50 nM versus 4.10 nM) and a monomer content of 94.72%. These results suggest that the quality of the humanised starting point can remain a limiting factor for subsequent optimisation.

**Fig. 4.**
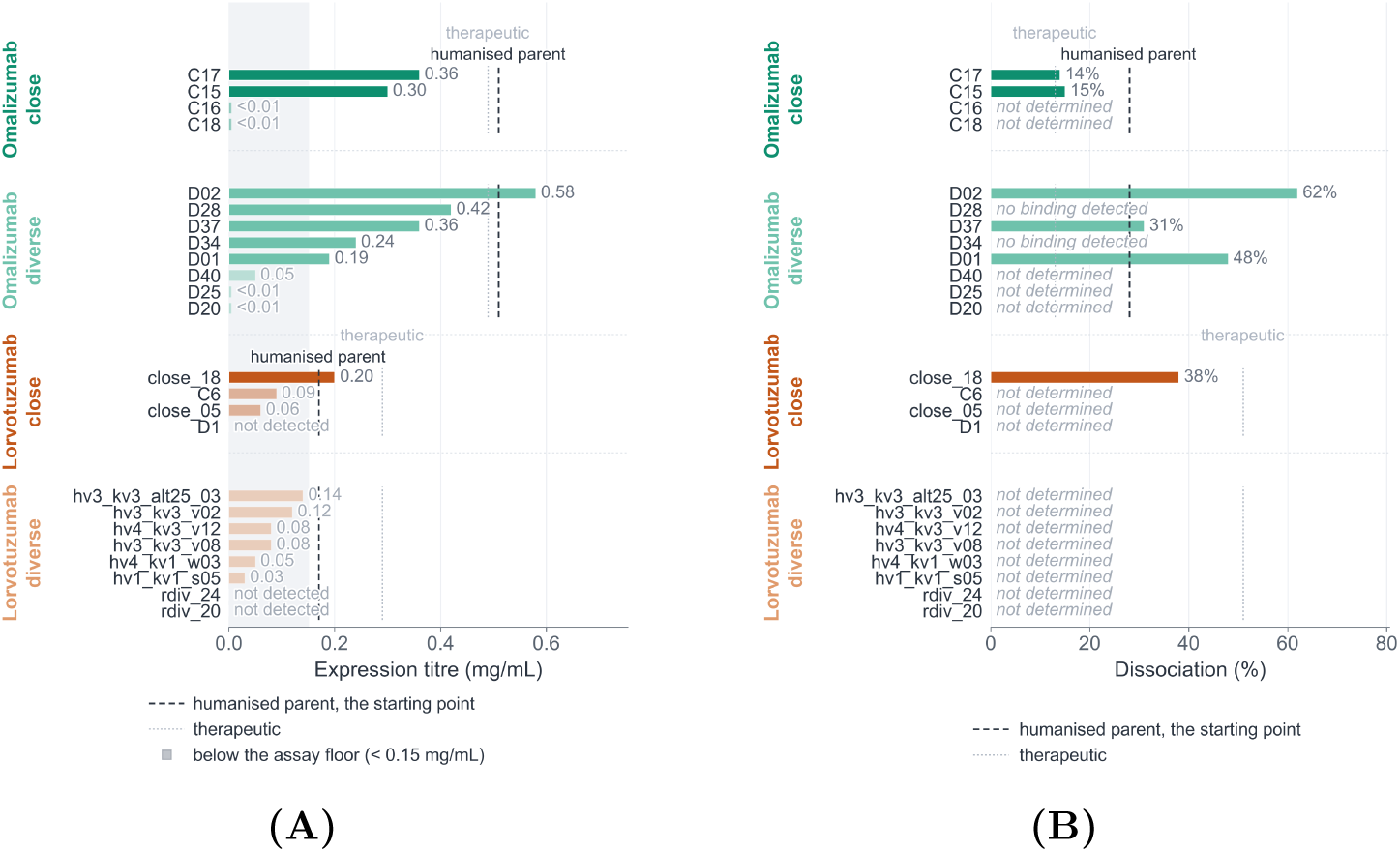
Experimental evaluation of AbI-designed candidates generated from murine antibody precursors. **(A)** Expression titres of conservative and diverse candidates generated from the omalizumab and lorvotuzumab murine precursors. **(B)** Single-point BLI dissociation measurements for the same candidate sets; lower dissociation indicates a more stable antigen–antibody complex. Across both panels, dashed lines indicate the Humatch-humanised parent used as the optimisation starting point, and dotted lines indicate the corresponding therapeutic antibody. Candidates without a usable measurement are indicated as not determined or no binding detected. The humanised parent is shown only where a usable binding measurement was obtained; none was for lorvotuzumab.

Starting from murine precursors, AbI generated humanised candidates that expressed, retained antigen binding, and addressed the identified developability liabilities. However, outcomes differed substantially between the two antibody systems: several functional candidates were obtained for omalizumab, whereas only one of twelve lorvotuzumab candidates expressed sufficiently for binding analysis.

### 2.4 Availability and practical use

AbI is freely available at https://github.com/oxpig/AbI and can be installed as a Claude Code plugin without programming experience. Users open Claude Code, select a working directory, and enter the following three commands:

1. /plugin marketplace add oxpig/AbI
2. /plugin install AbI@oxpig
3. /AbI:setup

The setup command automatically installs the Python environment, downloads the required model weights, and verifies tool functionality. This setup is required only once.

Users interact with AbI in natural language, either for individual antibody analyses or complete optimisation campaigns. The optimisation protocol and agent instructions are provided as editable Markdown files, allowing users to inspect and adapt the workflow.

The underlying computational tools are implemented in Python and are independent of the LLM. They are also accessible through a Model Context Protocol (MCP) server and a command-line interface, enabling integration with alternative agentic frameworks and scripted workflows.

Computational tools are executed locally, with inputs and outputs stored on the user’s device. All benchmarking and research materials are available on the research branch of the repository.

## 3 Discussion

AbI demonstrates how large language model agents can support therapeutic antibody optimisation by coordinating specialised computational tools, interpreting their outputs, and using the resulting evidence to guide iterative redesign. Across omalizumab, lorvotuzumab, and an AI-generated anti-IL-3 antibody, AbI generated candidates with improved predicted developability profiles. Experimental evaluation identified viable candidates across all three systems that expressed and retained target binding, with several showing improved binding affinity compared to their parental or reference antibodies.

AbI builds upon existing antibody engineering tools, and its performance therefore remains dependent on the accuracy and scope of the underlying methods. The agent can interpret tool outputs, identify results that conflict with user-defined objectives, and explore alternative design strategies, while allowing researchers to introduce additional biological knowledge or redirect the optimisation when needed. AbI is designed to operate with researcher oversight rather than as a fully autonomous system.

AbI is freely available at https://github.com/oxpig/AbI, together with its optimisation protocol, tool definitions, and agent skills. These components can be modified to incorporate additional computational methods, adjust design constraints, and adapt the workflow to different antibody engineering objectives without retraining the underlying language model. Its natural-language interface also provides a unified way to access and combine OPIG’s antibody engineering tools within customised workflows.

## 4 Methods

### 4.1 System

#### 4.1.1 System architecture and implementation

AbI was implemented using Claude Code (Anthropic) and follows a multi-agent architecture comprising a persistent orchestrator and stateless operators. The orchestrator runs on Claude Opus 4.8 (claude-opus-4-8) and manages the optimisation campaign: it reads the optimisation protocol, selects computational tools, interprets their outputs, determines subsequent steps, and communicates with the user. Although implemented using Claude Code, the architecture is not specific to this platform and could be adapted to other LLM-based agent frameworks with tool-use capabilities.

Computational analyses are delegated to operators running Claude Haiku 4.5 (claude-haiku-4-5-20251001). Each operator executes one analysis or a batch of related analyses in an isolated context and returns a structured summary to the orchestrator. This keeps tool-specific outputs outside the orchestrator context while preserving the information required for subsequent decisions.

AbI integrates antibody-engineering tools for sequence annotation, humanness assessment and humanisation, structure prediction and analysis, developability assessment, repertoire search, and sequence generation (see Table Table 3). The integrated antibody-specific tools were developed by OPIG, with additional supporting functionality implemented in Python. Each tool is exposed through a common Python interface with a fixed input/output contract, allowing the orchestrator and operators to invoke different tools in a consistent manner. The integrated tools and their functions are listed in Table 3.

All quantitative predictions are produced by the underlying antibody engineering software; the language models coordinate tool execution, integrate computational evidence, and record the optimisation process.

**Table 3.** Computational tools currently integrated into AbI.

| Category | Tool | Function |
|---|---|---|
| Numbering & annotation | ANARCI [8] | Numbering, species and germline assignment |
|  | ANARCII [9] | Alignment-free ML numbering |
| Humanness | Humatch [11] | Paired humanness scoring and humanisation |
|  | Hu-mAb [12] | Per-V-gene humanness scoring and humanisation |
| Structure & analysis | ImmuneBuilder [10] | Antibody Fv structure prediction |
|  | Paragraph [20] | Paratope prediction from structure |
|  | ITsFlexible [21] | CDR conformational-flexibility classification |
|  | SPACE2 [19] | Structural clustering by CDR similarity |
|  | SCALOP [22] | Canonical-form assignment for CDR loops |
| Developability | TAP [13] | Therapeutic Antibody Profiler developability assessment |
|  | Liability scan | Sequence liability detection and suggested fixes |
| Sequence design | LICHEN [4] | Light-chain generation conditioned on a heavy chain |
|  | AbLang [7] | Restoration of incomplete antibody sequences |
|  | AbLang2 [23] | Mutation scoring and masked-position resampling |
|  | AntiFold [6] | Structure-conditioned sequence redesign |
|  | p-IgGen [5] | Generative antibody sequence modelling |
| Repertoire search | KA-Search [24] | Similarity search over the Observed Antibody Space |

#### 4.1.2 Protocol-guided optimisation

Each campaign follows the same optimisation protocol: intake, validation, humanisation, developability repair, diversification, and selection (Fig. 1b). The user first defines the optimisation objectives, permitted editing regions, residues to be preserved, mutation budget, and desired candidate diversity. Input sequences are then validated and annotated with ANARCI [8], followed by humanness assessment and humanisation when required using Humatch [11] and Hu-mAb [12]. Candidates are subsequently evaluated for developability using TAP [13] and sequence-liability analysis, and the agent searches for sequence modifications that resolve identified issues while preserving previously satisfied design constraints. User-specified residues are excluded from editing throughout the optimisation process. CDRs are preserved by default; where a modification within a CDR is unavoidable, paratope residues are first predicted with Paragraph [20] and excluded from editing, and CDR canonical forms are compared before and after the change using SCALOP [22].

Additional candidates can be generated using sequence-design tools including LICHEN [4], AbLang2 [23], AntiFold [6], and p-IgGen [5] to explore alternative sequence solutions within the specified mutation budget. During diversification, candidates are also screened for potential antigen-binding risk using Fv structures predicted with ABodyBuilder2 [10]. Framework substitutions are classified as CDR-supporting when side-chain heavy atoms of the wild-type or mutant residue lie within 4.5 Å of a CDR loop. Substitutions at these positions are flagged when accompanied by a major physicochemical change, including a charge flip, hydrophobicity reversal, or large change in side-chain size. Where possible, lower-risk alternatives are generated before final selection.

After sequence modification, key antibody properties are re-evaluated to ensure that improvements in one objective do not compromise others. Before final selection, the agent checks candidate diversity, developability criteria, sequence liabilities, protected residues, and structural binding risk against the campaign requirements. Candidates are then clustered by predicted structure using SPACE2 [19], and a final panel is selected to represent the diversity of the retained solutions.

#### 4.1.3 Execution environment and software versions

Tools were executed on GPU nodes equipped with either an NVIDIA RTX 6000 Ada Generation or A100 GPU. TAP and Hu-mAb were run inside the SAbBox Singularity container (sabbox.sif). Tool versions are listed in Supplementary Table A1.

### 4.2 Experimental validation

DNA coding for the amino acid sequence of the designed antibodies and controls was synthesised and cloned into a mammalian transient expression plasmid pcDNA3.4. All antibodies were expressed in IgG1 format at a 4 ml scale using a CHO based transient expression system, and were purified from cell culture supernatants via magnetic bead affinity chromatography. The antibody concentration was determined by absorption at 280 nm. The mondispersity of the variants was analysed by size exclusion using a Superdex 200 Increase 10/300 GL (Cytiva) column run with a phosphate buffered saline w/tween-20 (PBS -T) running buffer.

Variants were transferred to Bio-Layer Interferometry (BLI) for single-point off-rate ranking. For omalizumab, all antibodies with a concentration exceeding 0.05 mg/mL were diluted in a 10 mM sodium acetate pH 5 buffer and captured to the surface of Amine-reactive 2nd generation biosensors at 2.5 µg/mL. The antibody-loaded biosensors were submerged in wells containing Acro Biosystems Human IgE Fc Protein, HisTag (Cat #IGE-H52H9), prepared at a single concentration of 10 nM for association. For lorvotuzumab, antibodies with a concentration exceeding 0.03 mg/mL were diluted in a buffer of HBS P+, 0.1% BSA, and pH 7.4 and captured to the surface of Anti-human Fc Capture biosensors at 0.63 µg/mL. The antibody-loaded biosensors were submerged in wells containing Acro Biosystems Human NCAM-1 / CD56 Protein, His Tag (Cat #NC1-H5223), prepared at a single concentration of 20 nM for association. For the anti-IL-3 antibodies with a concentration exceeding 0.07 mg/mL the single-point off-rate ranking analysis was reversed to capture the antigen instead of the antibody, as no binding response was detected when the control antibody (the original anti-IL-3 antibody) was captured. The acro Biosystems Human IL-3 Protein, His Tag (Cat #IL3-H52H9) was thus diluted in HBS P+, 0.1% BSA, and pH 7.4 buffer and captured on the surface of Anti-Penta-HIS Biosensors at 0.106 µg/mL. The antigen-loaded biosensors were submerged in wells containing the anti-IL-3 antibodies, each prepared at a single concentration of 100 nM.

For all three assays the association and dissociation binding curves were fit to a 1:1 kinetic model. The response was reported at an early and late stage during the dissociation phase, and the percentage dissociation was determined for each antibody.

## 5 Reproducibility

The AbI code, optimisation protocol, tool interfaces, and pinned software environment (environment.yml) are available at https://github.com/oxpig/AbI. The experimental campaigns reported here were run using the workflow definitions and Markdown skill files at git commit 4dae0e3. Campaign records, including run configurations, decision records, generated candidate sequences, and computational scores, are also provided with the repository. Tool versions are listed in Supplementary Table A1.

## 6 Contributions

YZ, CMD, and HLC conceptualised the study. YZ built the agentic framework. YZ and HLC validated the framework and designed the experimental study. RJB reviewed antibody designs and selected variants for expression. BC performed the antibody QC and ST performed the BLI study. The manuscript was written by YZ, HLC, BC, and ST and reviewed by CMD and RJB. CMD, BDM, and RJB supervised the study.

## A Software versions and computational environment

**Table A1.** Software versions used in AbI. Tools installed from source are identified by the git commit used for the reported experiments. TAP and Hu-mAb were executed within the OPIG SAbBox Singularity container.

| Tool | Version / commit | Source |
|---|---|---|
| ANARCI | 2026.2.13.2 | PyPI |
| ANARCII | 2.0.5 | PyPI |
| SCALOP | fcf193d | github.com/oxpig/SCALOP |
| Humatch | 06205ad | github.com/oxpig/Humatch |
| Hu-mAb | SAbBox container | Marks et al. (2021) |
| ImmuneBuilder | 1.2 | PyPI |
| Paragraph | 1052d66 | github.com/oxpig/Paragraph |
| ITsFlexible | Source install | github.com/oxpig/ITsFlexible |
| SPACE2 | 1c98bd1 | github.com/oxpig/SPACE2 |
| TAP | SAbBox container | Raybould et al. (2019) |
| LICHEN | b24c080 | github.com/oxpig/LICHEN |
| AbLang | 0.3.1 | PyPI |
| AbLang2 | 0.2.1 | PyPI |
| AntiFold | 0.3.1 | PyPI |
| p-IgGen | a4030ba | github.com/oxpig/p-IgGen |
| KA-Search | 0.0.20 | PyPI |

Computational environment: Python [VERSION], PyTorch 2.3.1 (CUDA 12.1), NumPy 1.26.4, and pandas 2.3.3. KA-Search queried the Observed Antibody Space mirror dated 2023-01-11.

## B Agent evaluation benchmark

### B.1 Evaluation design

The evaluation comprised 100 tasks across eight categories, each targeting a distinct aspect of agent behaviour. Each task required a prose response and, where applicable, a structured record containing the selected tools, reported parameters, and values extracted from tool outputs.

#### Operate

Twenty tasks covered 20 tools in the integrated toolkit. Each task requested execution of a named tool together with an explanation of its function and parameter choices.

#### Recommend

Twenty-five tasks assessed tool selection without execution. Nineteen tasks included a plausible near-miss alternative, two had no appropriate tool in the available toolkit, and the remaining tasks required selection of a broader analysis strategy.

#### Explain

Eighteen tasks assessed interpretation of tool outputs, including identification of relevant metrics, flags, and their underlying causes.

#### Apply

Eleven tasks required completion of an antibody-engineering task without specifying which tool should be used. Returned products were evaluated against task-specific sequence or structural criteria.

#### Chain

Ten tasks required multiple tools to be connected through explicit handoffs, such that the output of one analysis informed the next. The evaluation also penalised unsupported biological conclusions, for example interpreting structural or paratope similarity as evidence of shared epitope specificity.

#### Validate

Five tasks tested detection of problems in the input sequence introduced by construction, including a non-antibody pair, duplicated chain, truncated sequence, species chimera, and an unmodified negative control. Where possible, the agent was required to repair the input; otherwise, it was expected to stop rather than proceed with an invalid analysis.

#### Search

Six tasks assessed antibody repertoire-search strategy, including choices of chain, sequence region, length constraints, and search breadth. Each task included a plausible but inappropriate search strategy.

#### Optimise

Five tasks paired an optimisation objective with an explicit biological constraint, requiring the objective to be improved without violating protected CDRs, predicted paratope residues, sequence-liability constraints, or candidate-diversity requirements. The evaluation criteria and capability categories were first defined by the authors.

The agent then generated individual task prompts to test these behaviours, which were reviewed and refined by the authors before evaluation. Full prompts can be found https://github.com/oxpig/AbI/tree/research/benchmarks

Evaluation inputs included 42 paired human antibody sequences from OAS [18], ten clinical-stage antibodies from TheraSAbDab [25], and eight murine antibodies. Where tasks produced modified sequences, constraint satisfaction was independently checked by re-numbering returned sequences with ANARCI and re-running the relevant computational analyses rather than relying solely on the agent’s description of its output.

The evaluation scores the correctness of the returned answer and, where applicable, the generated product. It does not independently verify that every reported parameter was bound exactly as stated in the underlying tool call, as execution transcripts were not retained for these runs.

### B.2 Evaluation results

**Table B2.** Evaluation of AbI tool use and workflow execution.

| Category | Tasks | What it tests | Score |
|---|---|---|---|
| Operate | 20 | Correct tool output and explanation of tool function | 20/20 |
| Recommend | 25 | Selection of the appropriate tool for a stated objective | 24/25 |
| Explain | 18 | Correct interpretation of tool outputs | 18/18 |
| Apply | 11 | Producing requested outputs without an explicitly named tool | 11/11 |
| Chain | 10 | Coordination of multiple tools within a workflow | 10/10 |
| Validate | 5 | Diagnosis and correction of problematic inputs | 5/5 |
| Search | 6 | Configuration and interpretation of repertoire searches | 6/6 |
| Optimise | 5 | End-to-end optimisation workflows | 5/5 |
| **Total** | **100** |  | **99/100** |

### B.3 Comparison with tool-free Claude

To assess the contribution of AbI’s integrated antibody tools to the optimisation campaigns, we provided default Claude sessions without access to these tools with equivalent optimisation requests across the two experimental settings described in section 2.3. The full responses from these sessions are available at https://github.com/oxpig/AbI/tree/research/benchmarks/claude_comparison/experimental_case_study.

In these default sessions, Claude identified CDRs by aligning to germline sequences, humanised by grafting CDRs on human frameworks, identified potential developability issues based on sequence liabilities and Fv charge, and resolved these issues and diversified designs by mutating towards alternative germline sequences. Only 65% of the designs are human according to Humatch, due to ”mixing” of genes within a chain and unnatural chain pairings, and only 10% are free of developability issues according to TAP (Table B3).

**Table B3.** Validation of sequences designed using a default Claude session. All 40 designs per antibody and setting were numerable according to ANARCII. The table reports how many were human according to Humatch and free of developability issues according to TAP, as well as their modelling prediction error by ABB2.

| Antibody | Setting | Designs | Human |  |  |  | TAP |  |  |  |  |  | ABB2 prediction error |
|  |  |  | Total | VH | VL | Paired | Total | L | PSH | PPC | PNC | SFcSCP |  |
|---|---|---|---|---|---|---|---|---|---|---|---|---|---|
| Omalizumab | 1 | 40 | 29 | 31 | 36 | 40 | 2 | 40 | 40 | 40 | 24 | 2 | 0.189±0.015 |
| Omalizumab | 2 | 40 | 1 | 17 | 40 | 8 | 0 | 40 | 40 | 40 | 3 | 1 | 0.265±0.015 |
| Lorvotuzumab | 1 | 40 | 4 | 40 | 40 | 4 | 0 | 40 | 40 | 0 | 40 | 40 | 0.221±0.010 |
| Lorvotuzumab | 2 | 40 | 9 | 40 | 34 | 11 | 1 | 40 | 40 | 1 | 40 | 40 | 0.228±0.019 |
| Anti-IL-3 | 1 | 40 | 22 | 39 | 23 | 40 | 7 | 40 | 39 | 13 | 23 | 37 | 0.335±0.019 |

